# Metabolic analysis of HIV-1 infection in primary human CD4+ T cells

**DOI:** 10.64898/2026.12.28.777133

**Authors:** Emma A. Winn, George Jose, Geetanjali Venna, Manisha Ummadi, Reanna Lao, Eli Dugan, Maxwell I. Bennett, Benjamin J. Polacco, Hamid R. Baniasadi, Ujjwal Rathore, Robyn M. Kaake, Nevan J. Krogan, Erica L. Sanchez

**Affiliations:** Biological Sciences Department, University of Texas at Dallas, Richardson, TX 75080, USA; Quantitative Biosciences Institute (QBI), University of California, San Francisco, CA 94158, USA; J. David Gladstone Institutes, San Francisco, CA 94158, USA; Department of Medicine, University of California, San Francisco, CA 94143, USA; Department of Bioengineering and Therapeutic Sciences, University of California, San Francisco, CA 94158, USA; Department of Biochemistry, University of Texas Southwestern Medical Center, United States

## Abstract

Human immunodeficiency virus type 1 (HIV-1) infection is accompanied by extensive changes in host cellular metabolism that can influence viral replication and immune cell function. However, high-resolution quantitative metabolic profiling of HIV-1 infected primary CD4+ T cells remains limited. Here, we used targeted liquid chromatography-tandem mass spectrometry (LC-MS/MS) to quantify intracellular metabolites of primary human CD4+ T cells isolated from healthy donors following productive infection with a replication-competent HIV-1 reporter virus or mock infection. We identified and profiled 160 distinct metabolites spanning central carbon, amino acid, and nucleotide metabolism. Analysis of the 94 metabolites detected in both experimental batches identified six significantly altered metabolites (five increased and one decreased in abundance), whereas analysis of all 160 detected metabolites identified 31 significantly altered metabolites (17 increased and 14 decreased in abundance). HIV-1 infected samples showed increased abundance levels of glycolytic intermediates (fructose-1,6-bisphosphate, glyceraldehyde-3-phosphate, and pyruvate) and conditionally essential amino acids (glutamine, serine), accompanied by reduced abundance of dinucleotide cofactors (NAD+, NADP+, NADPH) and pyrimidine metabolites (dTTP, dCDP, CDP, and dihydroorotate). Integration with existing HIV-human protein-protein interaction networks and genome-wide CRISPR screens in primary human CD4+ T cells identified connections between altered metabolites and host factors involved in HIV-1 infection, including a potential link between NAD+ depletion and the anti-viral factor CD38. Together, these findings expand our understanding of the metabolic landscape of HIV-1 infection in primary human CD4⁺ T cells and identify metabolic pathways and candidate host factors for further mechanistic investigation.

## Introduction

An estimated 40 million individuals worldwide live with Human Immunodeficiency Virus type 1 (HIV-1), a retrovirus that establishes life-long persistence and, if untreated, progresses to acquired immunodeficiency syndrome (AIDS)^1^. While antiretroviral therapy (ART) successfully suppresses viremia below detection limits, ART does not eradicate latent viral reservoirs, requires life-long adherence, and can induce cumulative systemic toxicities^2–4^. Moreover, approximately 20-25% of individuals living with HIV lack consistent access to therapy^5^. With this, defining the molecular and biochemical host requirements that fuel productive infection remains critical for identifying new therapeutic targets and curative strategies. One way to address this need is through a comprehensive analysis of primary human samples, and the energetic building blocks required for HIV-1 viral persistence.

During productive infection of CD4+ Helper T Lymphocytes and other CD4+ immune cells (e.g. macrophages and dendritic cells), host cell machinery and metabolism is hijacked to support optimal virion production^6^. Targeted metabolomics is a powerful approach that identifies a set of metabolites for quantitative comparison across samples^7–10^. A previous study used Liquid Chromotography-Tandem Mass Spectrometry (LC-MS/MS) approaches to investigate 66 detected metabolites in HIV-1 infected primary human CD4+ T cells and macrophages compared to controls^9^. It is important to note that this study infected a group of primary human CD4+ T cells with HIV-1, then sorted the cells into positive and negative infection groups, then extracted and analyzed the intracellular metabolites. There is new evidence in the field of virology that suggests these virally challenged yet uninfected cells could potentially have metabolism that is different from uninfected mock cell groups^11,12^. Another study utilizing LC-MS/MS approaches looked into the altered intracellular amino acids in HIV-1 positive primary human CD4+ T cells compared to ΔENV, replication incompetent, controls^10^. This paper highlighted alterations in amino acids, such as taurine and phosphoethanolamine, and showed that glutamine is elevated in HIV-1 infected CD4+ T cells, and glutamine supports HIV-1 replication. Here we sought to extend these studies by profiling a broader range of intracellular metabolites in primary human CD4+ T cells undergoing productive infection relative to matched mock-infected controls

Using targeted bulk metabolomics, we identified 160 metabolites in primary CD4+ T cells from four independent donors, spanning amino acid, nucleotide, and central carbon metabolism. Of the 94 metabolites detected in both experimental batches, glutamine, serine, 4-aminobutyrate, sedoheptulose-7-phosphate, and adenosine were significantly elevated, whereas NAD+ was significantly reduced. Analysis of the complete dataset identified additional alterations in glycolytic intermediates, consistent with previous reports^13–16^, as well as changes in redox cofactors and pyrimidine metabolism. To place these findings in a functional context, we integrated our metabolomic data with previously published HIV-human protein interaction networks and genome-wide CRISPR activation (CRISPRa) and CRISPR knockout (CRISPRn) screens in primary human CD4+ T cells^17^. This analysis identified biochemical connections between altered metabolites and host factors involved in HIV-1 infection, including CD38, an anti-viral factor that hydrolyzes NAD+.

## Results

### HIV-1 Infection of Primary CD4+ T Cells Drives Metabolic Alterations

In order to characterize physiologically relevant HIV-regulated metabolites, we quantified metabolites from primary CD4+ T cells that were either mock, or HIV-1 infected (**Figure 1A**). Briefly, CD4+ T cells were isolated from peripheral blood mononuclear cells (PBMCs) of four healthy HIV-negative donors, and activated using anti-CD3/CD28/CD2 Immunocult. Activated CD4+ T cells were then infected by spinoculation with PBS (mock) or a GFP-tagged NL4.3 clone of the HIV-1 virus (HIV) to achieve high levels of HIV-1 infection by 3-4 days post infection. At 3 days post infection, CD4+ T cells were checked for viability (live/dead staining) and percent infection (GFP-positive) by flow cytometry (**Figure S1**). We achieved high levels of productive infection across all four independent donors, with approximately 30-41% of cells expressing GFP at the time of analysis (**Figure S1** and **Data S1**). At >20% infected/GFP positive, CD4+ T cells were collected, inactivated, and prepared for metabolite extraction and targeted Liquid Chromatography-Tandem Mass Spectrometry (LC-MS/MS) analysis (**Data S2a and Data S2b**).

**Figure 1.**
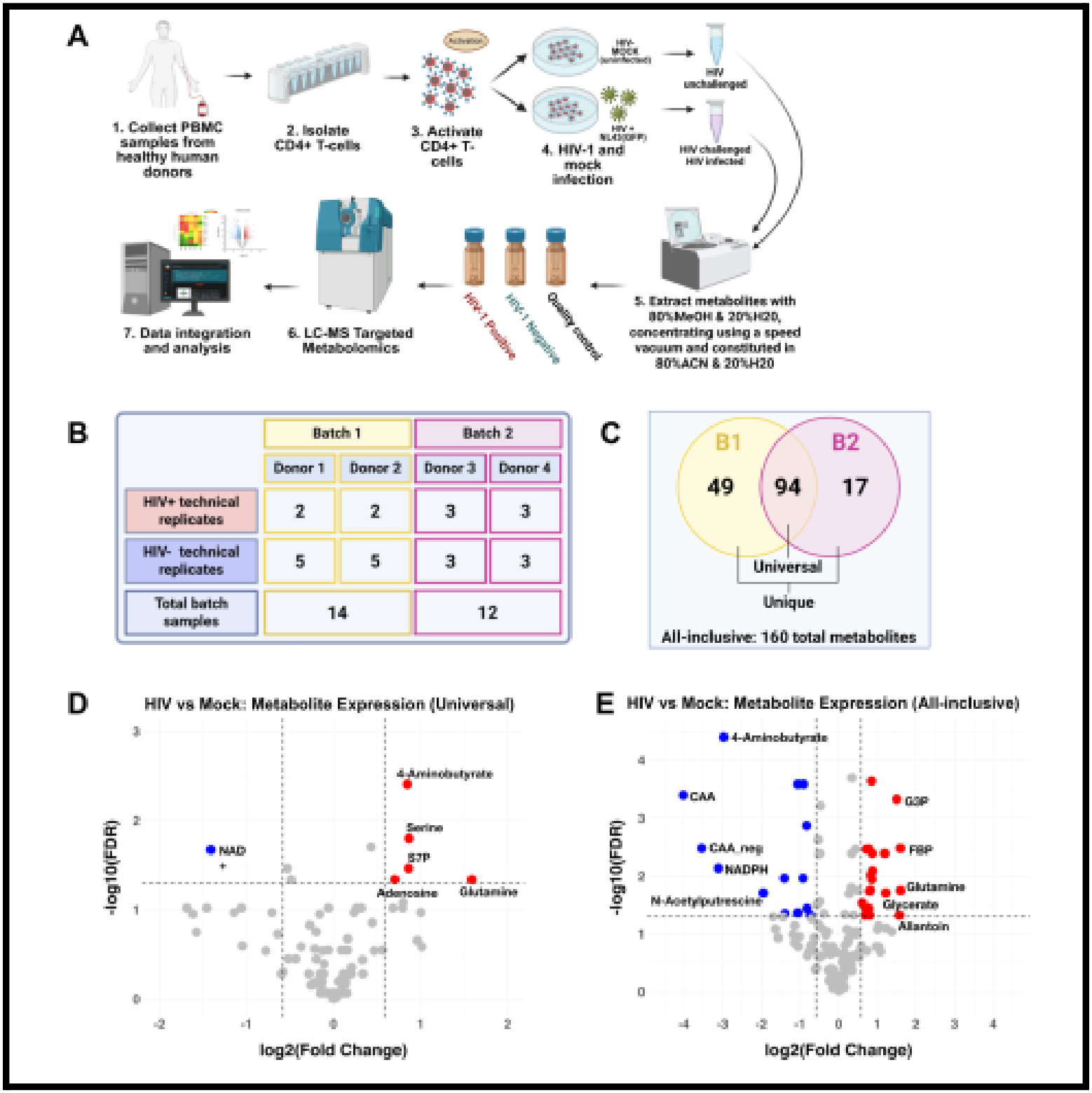
LC-MS metabolomics workflow and analysis of mock and HIV-1 infected primary human CD4+ T cells from healthy donors. (A) 1, peripheral blood mononuclear cells (PBMC) were collected, 2, then CD4+ T cells were isolated using magnetic negative selection and, 3, activated using ImmunoCult Human CD3/CD28/CD2 T cell activator. 4, the activated CD4+ T cells were either mock infected or infected with GFP-tagged NL4.3 strain of HIV-1. After being >20% infected, 5, the cells metabolites were extracted using 80% MeOH and 20% water. 6, The metabolites were run through LC-MS/MS Targeted Metabolomics using a Sciex QTRAP 6500+ mass spectrometer. Finally, 7, the metabolite abundance was integrated using the Omics Data Analyzer tool, and analyzed. Finally, 7, the metabolite abundances for batch1 and batch 2 were integrated and normalized by using relative log expression modeling, log2 transformation, and then with the Generalized Linear Mixed-Effects Model (GLMER). (B) Table breaking down the number of mock or HIV-1+ technical replicates in the 4 human donors within the two sample batches processed. (C) Venn diagram of the number of metabolites detected in batch 1 (B1 unique) and batch 2 (B2 unique), with the number of metabolites detected in both B1 and B2 (Universal) and all metabolites detected across B1 and B2 (All-inclusive). (D) (E) Volcano plots of the Universal metabolites detected and the All-Inclusive metabolites detected, respectively. The volcano plots represent the log2(Fold Change) on the x-axis, with the -log10(FDR) on the y-axis. Significantly elevated metabolites in HIV-1/Mock are represented by red dots, where significantly lowered metabolites in HIV-1/Mock are represented by blue dots. Significance = FC <0.67 or >1.5 (corresponding to Log2FC = <-0.585 or >0.585, respectively), and FDR <0.05.

The first batch of samples (B1 = Donor 1 and 2) included 5 mock-infected technical replicates and two HIV-1 infected technical replicates per donor. The second batch (B2 = Donor 3 and 4), includes 3 mock-infected technical replicates, and 3 HIV-1 infected technical replicates per donor (**Figure 1B**). In total, from all four donors combined, in both HIV-1 positive and mock samples, we detected and identified 160 metabolites: 143 metabolites in B1 (49 unique to B1); 111 metabolites in B2 (17 unique to B2); and 94 metabolites detected in both B1 and B2, which we refer to as Universal metabolites (**Figure 1C)**. Comparative quantification of the identified metabolites was done in two sets: 1) Universal; and 2) All-inclusive (Universal plus B1 and B2 unique). To address prominent batch effects in both Universal and All-inclusive data sets (**Figure S2**), Morisson Laboratory’s Omics Data Analyzer (ODA) 2.2.9 tool with R 4.5.0^18^ was used. The technical replicates for each donor and condition were averaged prior to Relative Log Expression (RLE) normalization method, and then data were log2-transformed before statistical tests and batch effect modelling were performed using Generalized Linear Mixed-Effects Models (GLMER). From the GLMER statistical model coefficient, we got the log2FC values and calculated the FC values (“Universal Metabolite Analysis, **Data S3A;** and “All-Inclusive Metabolite Analysis”, **S3B**).

In the Universal Metabolite Analysis, there are 5 significantly elevated metabolites (FC > 1.5, corresponding to Log2FC > 0,585, and FDR < 0.05), and one significantly lowered metabolite (FC < 0.67, corresponding to Log2FC < -0.585, and FDR < 0.05) in HIV-1 infected samples compared to the mock controls (**Figure 1D**). In the All-Inclusive Metabolite Analysis there are 17 significantly elevated metabolites, and 14 significantly lowered metabolites in the HIV-1 samples compared to the mock samples (**Figure 1E**).

### Universal Metabolite Analysis of HIV-1 infected CD4+ T cells highlights alterations in Central Carbon, Amino Acid, and Nucleotide Metabolism

To understand the metabolic alterations in HIV-1 infected CD4+ T cells, we first looked at specific pathways previously reported to be altered in HIV-1 infection, including central carbon metabolism intermediates, amino acids, and nucleotide metabolism (**Figure 2**) ^13,19–23^. NAD+ (FC=0.31), a vital metabolite involved in energy production in central carbon metabolism, and D-sedoheptulose-7-phosphate (S7P) (FC=1.82), a key intermediate in the pentose phosphate pathway both had significantly reduced abundance in HIV-1 infected samples compared to mock-infected samples (**Figure 2A**)^24^ We defined significance by a False Discovery Rate (FDR) of <0.05 and a Fold Change (FC) greater than 1.50 or less than 0.67.

**Figure 2.**
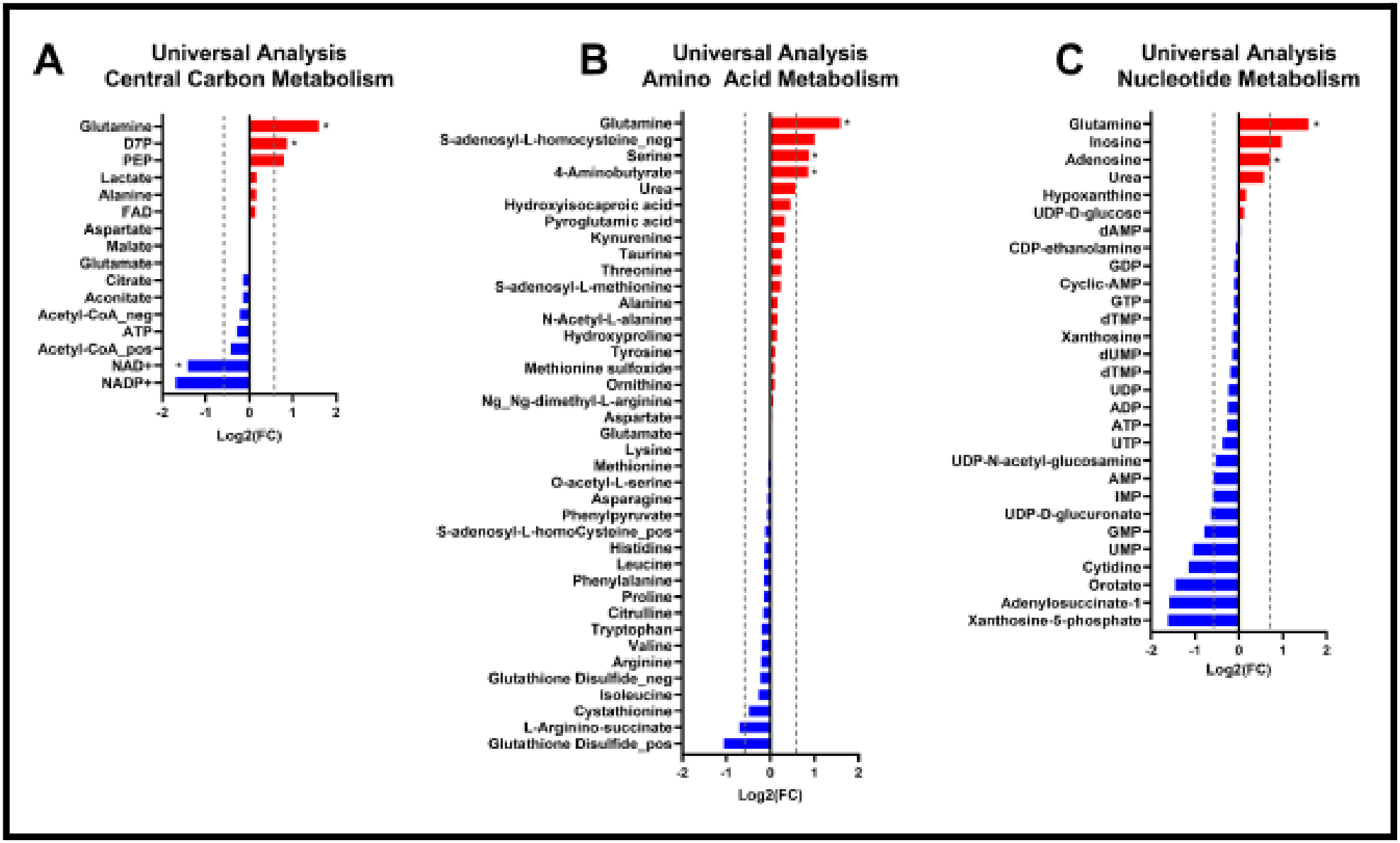
Universal Metabolite Analysis Comparing HIV-1/Mock Across Four Donors Identifies Alterations in Central Carbon, Amino Acid, and Nucleotide Metabolites. (A) Bar graphs of the central carbon metabolites from the Universal Metabolite Analysis (metabolites detected in both B1 and B2). For Figure 2A-2C, the log2FC values were calculated using the RLE normalized data (B) Bar graphs of the amino acid metabolism intermediates from the Universal Metabolite Analysis (C) Nucleotide metabolism intermediates from the Universal Metabolite Analysis. Dotted vertical lines indicate log2(1.5 or .67). *Significance = FC <0.67 or >1.5 (corresponding to Log2FC = <-0.585 or >0.585, respectively) and FDR <0.05.

Glutamine is the most abundant amino acid found in the human body and has been previously shown to be elevated in HIV-1 infected primary CD4+ T cells compared to △ENV controls^10,25^. In our Universal Metabolite Analysis we corroborate these findings and report a 3.01 FC increase in HIV-1 compared to mock infection. Interestingly, while the previous study^10,25^ did not identify serine as being regulated by HIV-1 infection, our results indicate a significant upregulation of serine (FC=1.83) in the HIV-1 infected samples (**Figure 2B**), potentially indicating differences in cell metabolism resulting from using △ENV controls versus mock infected controls. A non-proteinogenic amino acid called 4-aminobutyrate, or γ-aminobutyric acid (GABA) was also identified as significantly upregulated in HIV-1 compared to mock controls (FC=1.80); this amino acid has been studied in people living with HIV (PLWH) who are undergoing ART treatments, but until now has not been studied in HIV-1 infected primary CD4+ T cells compared to mock controls^26^.

Finally, we wanted to understand how nucleotide metabolism changed in our dataset in HIV-1 primary CD4+ T cells compared to mock controls (**Figure 2C**). Adenosine (FC=1.63) was significantly elevated in abundance in the HIV-1 infected samples compared to the mock control samples. Inosine, a central intermediate in purine metabolism, did not meet our cutoff for significance, but did trend as upregulated in the HIV-1 infected samples compared to the mock controls (FC=1.95, FDR=0.22). Overall, our universal metabolites, metabolites detected in both batches of samples, show key alterations in HIV-1 infected CD4+ T cells, such as elevated glutamine abundance, while also highlighting novel findings with elevated levels of 4-aminobutyrate.

### All-Inclusive Metabolite Analysis of HIV-1 infected CD4+ T cells highlights alterations in glycolysis and conditionally essential amino acid metabolism

Our Universal Metabolite Analysis included only metabolites detected in both batches. For the All-inclusive Metabolite Analysis, we included all metabolites detected in both the unique or universal metabolites detected (**Figure 1C**). For a metabolite to be included in our data analysis, it must be detected in both of the donors in a batch (i.e. donor 1 and 2 for B1, or donor 3 and 4 for B2), and in both the HIV-1 and mock infected samples. There were a total of 160 metabolites included in this dataset, with 17 being significantly elevated and 14 being significantly lowered in abundance in the HIV-1 positive samples compared to mock. We used the same significance criteria previously mentioned for our analysis. We then investigated the metabolites involved in key pathways of interest, central carbon, amino acid, and nucleotide metabolism. We analyzed the All-Inclusive dataset, in addition to the Universal analysis, to appreciate all of the metabolic alterations involved with HIV-1 infection of primary CD4+ T cells. Through this All-Inclusive analysis, three pathways stood out as being significantly altered, central carbon metabolism pathways, glycolysis, the citric acid cycle (TCA), and the pentose phosphate pathway (PPP), as well as essential amino acid metabolism, and pyrimidine metabolism.

First we looked at the key central carbon metabolism pathways, glycolysis, the TCA cycle, and PPP. It is well established in the literature that glycolysis is a key pathway altered in HIV-1 infected CD4+ T cells^9,13,15,22^. For the All-Inclusive Metabolite Analysis, 7 glycolytic intermediates were detected, which were all elevated in HIV-1 infected samples compared to mock-infected samples (**Figure 3A**): pyruvate (FC=1.72), phosphoenolpyruvate (PEP) (FC=1.75), dihydroxyacetone phosphate (DHAP) (FC=1.26), glyceraldehyde-3-phosphate (G3P) (FC=2.84), fructose-1,6-bisphosphate (FBP) (FC=3.03), fructose-6-phosphate (F6P) (FC=1.81), and glucose-6-phosphate (G6P) (FC=2.05). The second important pathway in central carbon metabolism we looked at is the TCA cycle, a vital pathway for energy metabolism and amino acid production. Our All-Inclusive Metabolite Analysis reports that 7 TCA cycle intermediates were detected (**Figure 3B**), including acetyl-CoA, citrate, aconitate, isocitrate, a-ketoglutarate, fumarate, and malate. Isocitrate (FC=0.44) showed a trend toward reduced abundance in HIV-1 infected samples compared to the mock controls (nominal p=0.041), but did not meet the FDR threshold. The last core central carbon metabolism pathway we looked into was the pentose phosphate pathway. Our dataset detected two pentose phosphate pathway intermediates (**Figure 3C**), D-sedohepulose-7-phosphate (S7P) and 6-phospho-d-gluconate (6PG). S7P (FC=1.84) was significantly elevated in HIV-1 samples compared to mock-infected samples. 6PG (FC=0.56) levels were significantly reduced in HIV-1 samples. Other metabolites involved with these pathways that were significantly altered include succinate, hexose-phosphate, and glycerate (**Figure S3**). Overall, our dataset showed dysregulation in several key central carbon pathway intermediates in HIV-1 infected samples compared to our mock controls.

**Figure 3.**
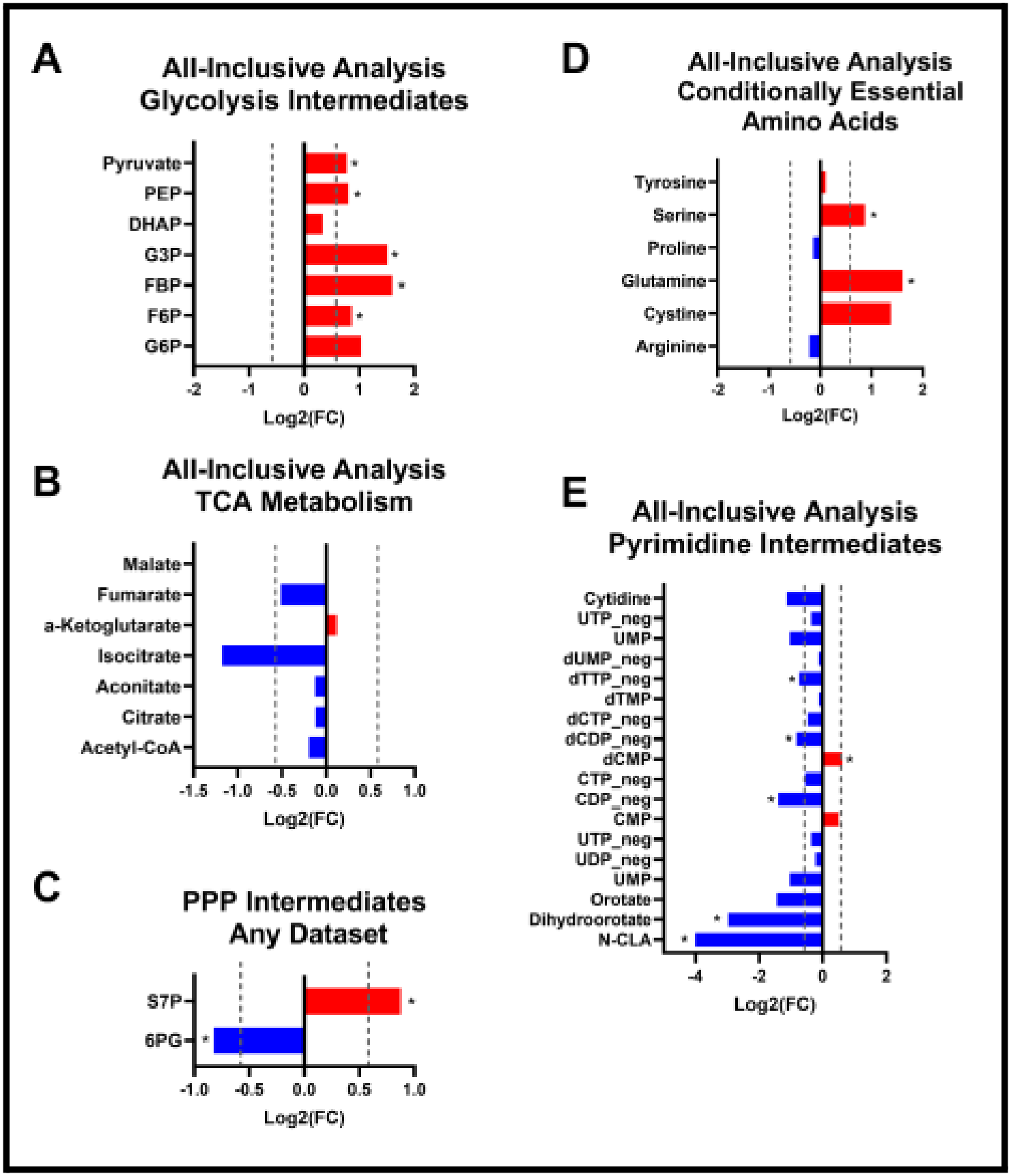
All-Inclusive Metabolite Analysis Comparing HIV-1/Mock Across Four Donors Identifies Alterations in Central Carbon, Amino Acid, and Nucleotide Metabolites. (A) Bar graphs of the glycolytic intermediates from the unique analysis (metabolites detected in either B1 or B2). (B) Bar graphs of the tricarboxylic acid (TCA) cycle metabolism intermediates from the unique analysis. (C) Bar graphs of the Pentose Phosphate (PPP) intermediates from the All-Inclusive analysis. (D) Bar graphs of the conditionally essential amino acids from the unique analysis. (E) Bar graphs of the pyrimidine metabolism intermediates from the unique analysis. Dotted vertical lines indicate log2(1.5 or .67). * = FC <0.67 or >1.5 and FDR <0.05 (corresponding to Log2FC = <-0.585 or >0.585, respectively).

To understand amino acid metabolism, we categorized detected amino acid metabolites into four groups: conditionally essential (**Figure 3D**), nonessential (**Figure S4A**), essential (**Figure S4B**), and polyamines and other amino acid derivatives (**Figure S4C**). Nonessential amino acids are produced by the body, essential amino acids are not produced by the body and need to be acquired through diet, and conditionally essential amino acids are typically nonessential, but during times of stress and illness need to be obtained through diet. 19 of 20 amino acids were detected in our All-Inclusive Metabolite Analysis, except glycine, which remained undetected across all samples. This is possibly due to glycine depletion as it was converted into purines, glutathione, or other metabolic products. From the amino acids detected, there were no significant alterations or trends in the essential amino acids, histidine, isoleucine, leucine, lysine, methionine, phenylalanine, threonine, tryptophan, and valine. Similar results were found with the nonessential amino acids, glutamate, aspartate, asparagine, and alanine. Of the conditionally essential amino acids detected, glutamine (FC=3.04) and serine (FC=1.83) were significantly elevated in the HIV-1 samples. Other conditionally essential amino acids detected, tyrosine, proline, and arginine, remained unchanged in the HIV-1 infected samples. Cystine (FC=2.60) had elevated levels of abundance in the HIV-1 infected samples compared to mock controls, and while the FDR=0.09 cystine had a nominal p-value at 0.036. Other metabolites involved in amino acid metabolism were significantly altered (**Figure S4C**). N-acetylputrescine (FC=0.26), N6-acetyl-L-lysine (FC=0.53), L-argino-succinate (FC=0.62), glutathione disulfide (FC=0.48), and ethanolamine (FC=0.48) were all significantly lowered in abundance in the HIV-1 infected samples compared to the mock controls. Hydroxyphenylacetic acid (FC=1.79) and 4-aminobutyrate (FC=1.81) had significantly elevated abundance in the HIV-1 infected samples compared to the mock controls. Overall, the selective increase in glutamine and serine abundance, in the absence of widespread changes in other proteinogenic amino acids, highlights alterations in specific amino acid pools.

Our data shows that both purine and pyrimidine metabolism are altered during HIV-1 infection in primary CD4+ T cells. Five metabolic intermediates in the pyrimidine synthesis pathway (**Figure 3E**) were significantly lowered metabolites in HIV-1 infected cells compared to mock infected cells: dTTP (FC=0.60), dCDP (FC=0.57), CDP (FC=0.38), dihydroorotate (FC=0.13), and N-Carbamoyl-L-aspartate (N-CLA) (FC=0.06). The metabolite dCMP (FC=1.53), a deoxyribonucleotide, was significantly elevated in HIV-1 infected samples compared to mock-infected samples. Other significantly altered metabolites involved in nucleotide metabolism (**Figure S5A**) include allantoin (FC=2.98) and folate (FC=2.29), which were all elevated. NADPH was the only significantly reduced metabolite, for HIV-1 infected samples compared to mock-infection, while orotate (FC=0.37) showed a trend of being lowered in the HIV-1 samples. For purine metabolism (**Figure S5B**), adenosine (FC=1.64) was the only metabolite significantly altered in the HIV-1 infected samples compared to mock-infected samples. All other purine metabolites detected were not significantly altered. Overall, investigating all of the metabolites in our dataset highlighted metabolic alterations in central carbon, amino acid, and nucleotide metabolism, which are key pathways involved in the production of building blocks for new virions.

### HIV-regulated Metabolites are linked to metabolic pathways containing HIV interacting and regulatory proteins and genes

Finally, we wanted to further understand alterations in HIV infected primary CD4+ T cells using a multi-omic analysis. To this end, metabolites were mapped as substrates or products of specific proteins in metabolic pathways to derive a metabolite-to-protein relationship. Briefly, metabolite common names were mapped to KEGG compound IDs, compound IDs were mapped to KEGG reactions, reactions were mapped to KEGG orthologs, and orthologs to proteins. The proteins that directly produced, consumed, or used a metabolite as a cofactor were extracted and filtered by proteins involved in HIV as reported in two previous publications: 1) HIV-human protein-protein interactions (PPIs)^27^; and 2) HIV pro-viral and anti-viral factors^17^. HIV-1 regulated metabolites, plus the extracted HIV-host PPIs and functionally relevant proteins were used to generate an interaction-pathway network (**Figure 4**).

**Figure 4.**
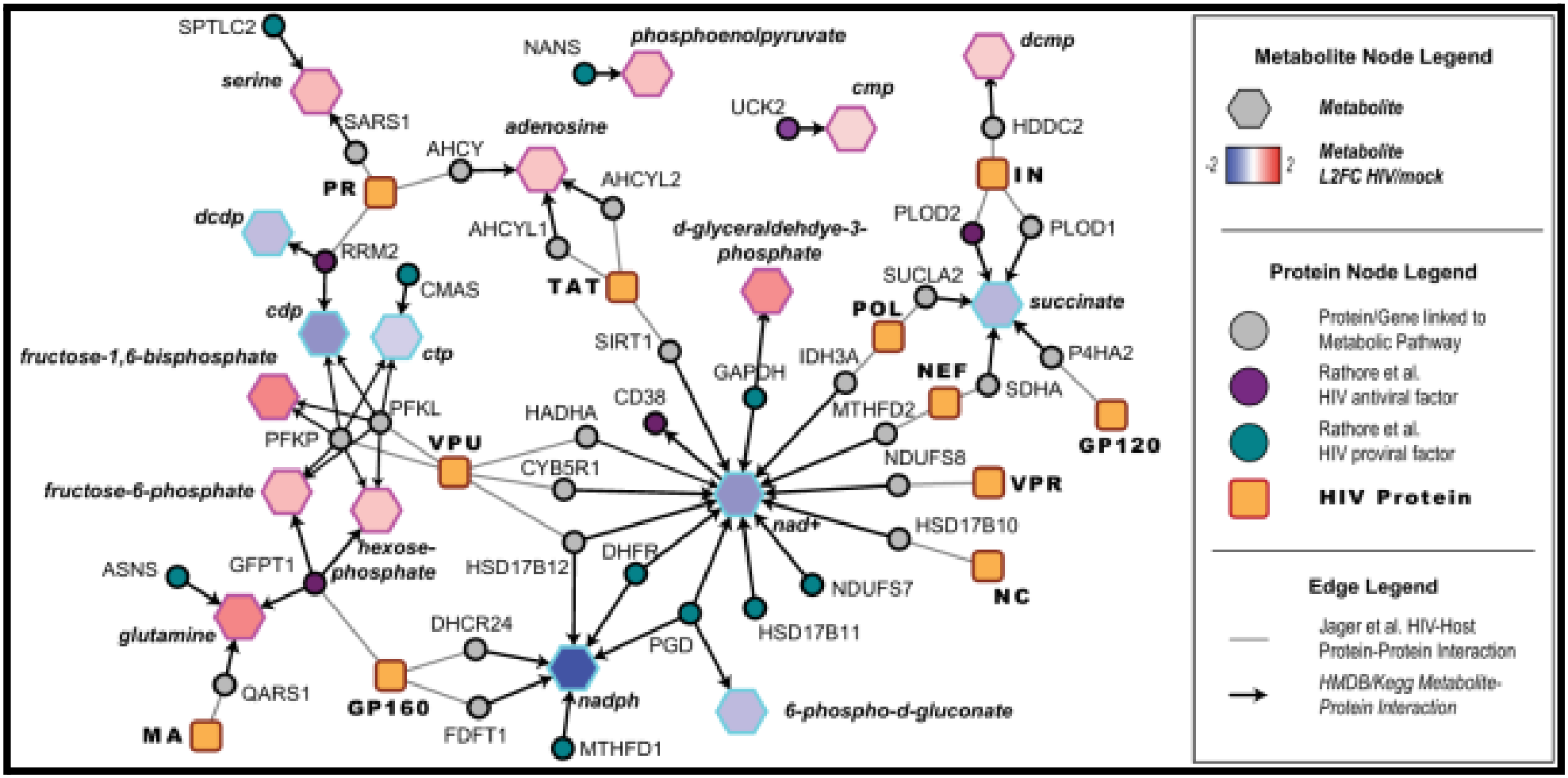
Network representation of proteins is associated with HIV-related metabolic pathways. Network diagram of HIV-related proteins that are part of the metabolic pathways that consume or produce HIV-regulated metabolites. Significant HIV-regulated metabolites (p-value) are represented by hexagonal nodes and colored by their log2 fold-change (L2FC) comparing abundance in HIV versus Mock samples. HIV-related proteins are derived from two publications: 1) the HIV-human protein-protein interaction (PPI) network produced by affinity purification mass spectrometry (AP-MS) in Jager et. al., which is represented by grey edges connecting human proteins (circular nodes) to HIV proteins (square yellow nodes); and 2) a global CRISPR-activation and CRISPR-knockout screen performed in primary CD4+ T cells in Rathore et al. that identified HIV pro-viral (green circular nodes) and anti-viral (purple circular nodes) factors.

The HIV-human protein interaction dataset comprised 497 high-confidence interactions for 18 HIV-1 proteins identified by affinity purification mass spectrometry (AP-MS) in HEK293 and Jurkat cells^19^. We also incorporated pro-viral and anti-viral host factors identified in genome-wide CRISPRa and CRISPRn screens in primary human CD4+ T cells^18^. The resulting network connected 17 metabolites to HIV-interacting host proteins and 15 host factors identified in the CRISPR screens, including five anti-viral and ten pro-viral factors (Figure 4). NAD+, one of the most strongly depleted metabolites in our dataset, was connected to several redox-related enzymes and to CD38, an NAD+ hydrolyzing enzyme identified as an anti-viral factor. Glutamine, which was significantly elevated in HIV-1 infected samples, was connected to ASNS and GFPT1, two glutamine-utilizing enzymes identified as pro-viral and anti-viral factors, respectively. The network also included enzymes involved in nucleotide biosynthesis and salvage, including RRM2, UCK2, and DHFR. These associations provide a functional context for the observed metabolic changes.

## Discussion

Metabolic reprogramming is a defining hallmark of viral pathogenesis. In this study, we coupled targeted LC-MS/MS with statistical modeling to quantify intracellular metabolites in primary human CD4+ T cells undergoing productive HIV-1 infection (**Figure S1**) relative to mock infected cells from the same four donors. While previous studies have explored how HIV-1 infection of CD4+ T cells alters metabolic pathways, these studies were limited by detecting far fewer metabolites in their samples ^9^. One early study used LC-MS/MS as a tool for investigating metabolic alterations in HIV-1 infected primary CD4+ T cells and macrophages^9^; they looked at a limited list of metabolic pathway intermediates, and focused on confirming LC-MS/MS as a valid tool for investigating HIV-1 altered host cell metabolism. Like this study in CD4+ T cells, we found significantly elevated abundance levels for hexose-phosphate, FBP, G3P, and PEP. Interestingly, unlike in macrophages, in our dataset F6P and Pyruvate were significantly elevated in HIV-1 infected samples while a previously published study showed no change^9^. Other interesting differences in our dataset were that we saw significantly lower levels of NAD+, NADP+, and NADPH, in HIV-1 samples compared to mock samples, while the 2011 study saw no significant changes with these metabolites. In particular, reduced NAD+ abundance was detected in the analysis spanning all four donors. Given the roles of these cofactors in energy metabolism, biosynthesis, and redox homeostasis, altered cofactor availability may be an important feature of HIV-1-associated metabolic changes.

In our metabolomics dataset, several metabolites from the glycolysis, tricarboxylic acid (TCA) cycle, and the pentose phosphate pathway (PPP) were altered by HIV-1 infection, compared to mock-infected controls. All major glycolytic intermediates detected had elevated levels of abundance in HIV-infected cells, including: Hexose-phosphate, pyruvate, dihydroxyacetone-phosphate (DHAP), glyceraldehyde-3-phosphate (G3P), fructose-1,6-bisphosphate (FBP), fructose-6-phosphate (F6P), and phosphoenolpyruvate (PEP). Glycolysis has been well studied in HIV-1 infection of CD4+ T cells, and glycolytic intermediates are known to be elevated during HIV-1 infection ^13–16^. Glycolysis is known to contribute to virion production, and decreased rates of glycolysis have been linked to HIV-1 establishment of latency ^23^. There are several papers that show that oxidative phosphorylation is dysregulated in HIV-1 infection ^22,28^. While some studies have shown that HIV-1 shifts host cell metabolism away from oxidative phosphorylation and to an aerobic glycolytic state, also known as the Warburg effect, several other papers have shown that oxidative phosphorylation is elevated during infection and is needed for HIV-1 replication ^22^. A previous study has shown that in HIV-1 infected CD4+ T cells, isocitrate and aconitate levels are significantly elevated^9^. Isocitrate and citrate are TCA cycle intermediates that indirectly affect oxidative phosphorylation ^29^. Our data differs with this, as aconitate was not significantly altered, and isocitrate showed a trend toward lower abundance in HIV-1 infected CD4+ T cells compared to mock infected samples. Other TCA cycle intermediates detected in our dataset, including malate, fumarate, a-ketoglutarate, citrate, and acetyl-CoA, showed either no change or a trend toward being lowered during HIV-1 infection. It is possible that our data may differ from that reported in previous publications due to true biological variability across donors, or differences in our experimental conditions including CD4+ T cell isolation and HIV infection protocols, infection rate, timepoint of collection, cell viability, and LC-MS/MS and downstream analyses.

Upon analyzing amino acid metabolic alterations in our dataset, glutamine and serine were significantly elevated, while cystine showed a trend toward increased abundance in HIV-1 infected samples compared to mock-infected controls. There were no significant changes in either essential amino acids and non-essential amino acids. Conditionally essential amino acids are non-essential amino acids that are produced in the body under normal conditions, but are required through diet during times of illness or cell stress states ^30^. A well studied conditionally essential amino acid, glutamine, plays a critical role in viral replication and several metabolic pathways, and was significantly elevated in our HIV-1 infected samples. Another conditionally essential amino acid, cystine, has limited literature on the alterations of this metabolite during HIV-1 infection of CD4+ T cells, but was elevated in our dataset in the HIV-1 infected samples. Some papers show that cystine levels have decreased during infection, while other papers show there is no change in HIV-1 infected cells^31,32^. Increased levels of cystine have been tied to oxidative stress, as cystine is important in glutathione synthesis^33^. Our dataset also reported a trend in elevated abundance levels of S-adenosyl-L-homocysteine (SAH), and a trend in lower abundance levels of glutathione disulfide (GSSG). S-adenosyl-L-methionine is methylated to produce SAH, which is then converted to homocysteine^34,35^. With serine, the homocysteine is converted to cysteine, and then converted to glutathione and then GSSG. Cystine is trafficked from outside of the cell into the cell, to be converted into cysteine involved in this pathway. While our dataset saw no significant change in levels of methionine, S-adenosyl-L-methionine, and glutathione, there was dysregulation in several metabolites involved in this pathway. The elevated levels of SAH, serine, and cystine paired with lowered levels of cystathionine and GSSG could potentially indicate dysregulation of this transsulfuration pathway and need for more antioxidant defense.

We also saw dysregulation in the pyrimidine metabolism intermediates, with most of the metabolites detected in this pathway trending towards being lowered in abundance in the HIV-1 infected samples compared to controls. The only pyrimidine metabolite with elevated levels of abundance, in HIV-1 infected samples, is dCMP. dCMP has been key in the development of nucleoside reverse transcriptase inhibitors (NRTIs) are important antiretroviral drug therapies for people living with HIV^36^. The significantly lowered pyrimidine metabolites in HIV-1 infection of CD4+ T cells are dTTP, dCDP, CDP, dihydroorotate, and N-Carbamoyl-L-aspartate. N-carbamoyl-L-aspartate is a precursor for dihydroorotate, and there is no current literature for how this metabolite profile is altered in HIV-1 infection of CD4+ T cells. UMP and orotate also showed a trend of lowered abundance in the HIV-1 infected samples. For the purine metabolism intermediates, the only metabolite significantly altered was adenosine, elevated in the HIV-1 infected samples. Early HIV-1 studies of individuals with acute HIV-1 infection have significantly lowered plasma levels of pyrimidine ribonucleotides compared to purine ribonucleotides. Other elevated metabolites involved in nucleotide metabolism include folate and allantoin, with NADPH being the only lowered metabolite in the HIV-1 infected samples.

Finally, we generated an integrative network mapping our metabolite data with two previously published HIV-human protein interaction and functional genetic datasets. The first study identified 497 interactions between HIV-1 proteins and human proteins in HEK293 and Jurkat cells. The second is from a study that utilized CRISPR activation and CRISPR knockout to profile HIV-1 anti-viral and pro-viral factors in primary human CD4+ T cells. NAD+ had the most interactions in this network, with connections to several enzymes that use NAD+ as a redox cofactor and to CD38, which was identified as an anti-viral factor. Its high connectivity may also reflect its widespread use as a metabolic cofactor. CD38 degrades NAD+, and upregulation of CD38 has been tied to accelerated immune cell aging and metabolic exhaustion^37–40^. Elevated CD38 expression has been associated with immune activation in HIV-1 infection, and CD38 on lymphocytes from individuals with HIV has been shown to retain NADase activity^41^. Díaz-Basilio et al. showed that CD38 enzymatic activity reduces intracellular NAD+ availability in Jurkat cells and that inhibiting CD38 activity partially restores metabolic and functional responses in memory CD4+ T cells from individuals with chronic HIV infection. These findings raise the possibility that CD38 contributes to NAD+ depletion in our study. Interestingly, CD38 expression has also been reported to reduce susceptibility to HIV-1 infection, potentially by interfering with viral attachment. Thus, CD38 may negatively regulate HIV-1 infection while contributing to immune dysfunction during chronic disease^42,43^. Whether its anti-viral effect is linked to NADase activity and whether CD38 contributes to NAD+ depletion in our samples remains to be determined. The NAD+-dependent deacetylase sirtuin 1 (SIRT1) has also been shown to be inhibited by HIV-1 Tat^44–46^. Unlike enzymes that interconvert NAD+ and NADH, CD38 and SIRT1 consume NAD+ in their catalytic reactions

The HIV-1 accessory protein, VPU, also has connections in the network map to NAD+ through HADHA, CYB5R1, and HSD17B12. HADHA is a mitochondrial enzyme that is involved in fatty acid oxidation. While HADHA has been linked to VPU through PPI studies, there is very limited literature on the functional context ^27,47^. CYB5R1 is a cytochrome B reductase, involved in lipid metabolism, electron transfer, and cellular redox regulation. Similarly, HADHA has been connected to VPU, but the functional content of this connection has not been explored, but CYB5R1 is known to rely on NAD+ for cellular redox regulation ^27,47,48^. HSD17B12 is involved in lipid metabolism and long chain fatty acid elongation, and also has no functional ties to the VPU viral protein. All of these proteins are linked to lipid metabolism, and VPU has been tied to peroxisome degradation, hinting at a potential connection, but further analysis is required to confirm this^27,47,49^.

Another interesting connection to NAD+ is IDH3A, which interacts with the HIV-1 protein polymerase (POL). POL encodes for protease, reverse transcriptase, and integrase, three crucial enzymes in HIV-1 viral replication. IDH3A is a rate limiting enzyme of the TCA cycle that requires NAD+. IDH3A levels were significantly elevated in HIV-1 transgenic mice, further tying this alteration with TCA cycle dysregulation shown in this dataset and previous datasets, but the literature does not show further connections between POL with IDH3A and NAD+ ^9,50^.

Glutamine has the largest fold increase in abundance of all the metabolites identified in the network graph and is connected to host protein QARS1, HIV pro-viral factor ASNS, and HIV anti-viral factor GFPT1. It has been shown that HIV-1 infected cells have elevated glutamine concentration and altered glutamine metabolizing enzyme expression levels ^10^. However, of the enzymes catalyzing the conversion from glutamine to glutamic acid, GFPT1 was shown to be unchanged in infected cells. Its role as the rate limiting step in the hexosamine pathway connects it to fructose-6-phosphate and hexose. ASNS upregulation in CMV and HIV is thought to modulate viral replication and protein synthesis ^51^. The opposing HIV-1 infection phenotypes associated with ASNS and GFPT1 in the CRISPR screens raise the possibility that the metabolic fate of glutamine, rather than its abundance alone, may influence cellular permissiveness to HIV-1. Whether these phenotypes are mediated by their enzymatic activities remains to be determined. QARS1 is connected to the HIV protein structural protein MA, but there is little research establishing a connection between the two.

Our study has identified several targets for further investigation. While this study provides an integrated analysis of metabolomic, protein interaction, and functional genetic datasets of HIV-1 infection, several experimental considerations should be noted for future studies. First, while targeted LC-MS/MS provides precise quantitative measurements of steady-state metabolite pools, static concentrations do not directly establish pathway flux. For example, whether depleted pyrimidine intermediates specifically reflect accelerated consumption or enzymatic blockade cannot be determined from steady-state levels alone. Future studies employing stable isotope tracing (i.e [U-^13^C]-glucose and [U-^13^C, ^15^N]-glutamine) are required to measure directional metabolic flux directly. Second, while primary cells from four independent donors captured consistent biological trends, inter-donor variability remains an inherent feature of primary human immune cell biology. Finally, our bulk metabolomic approach captures changes associated with HIV-1 infection at the population level, which may reflect metabolic alterations in both productively infected and bystander cells. In conclusion, this study expands our view of the metabolomic landscape of productive HIV-1 infection in primary human CD4+ T cells. By linking specific metabolic perturbations directly to HIV-1 physical interactomes and functional CRISPR pro-viral factors, our findings provide a functional framework that may be used to guide the development of host-directed metabolic therapeutics against HIV-1.

## Methods

### CD4+ T cell isolation and culture conditions

Primary CD4+ T cells were isolated and cultured as previously described (PMID: 42013838). Briefly, primary human CD4+ T cells were obtained from PBMC-enriched leukapheresis products (1/10th Leukopaks; STEMCELL Technologies, cat. no. 200-0092) from healthy donors. Informed written consent was provided for all samples in accordance with institutionally reviewed procedures (STEMCELL Technologies). CD4+ T cells were isolated from Leukopaks by magnetic negative selection using the EasySep Human CD4+ T Cell Isolation Kit according to the manufacturer’s recommended protocol (STEMCELL Technologies, cat. no. 100-0696). Following isolation, cell purity was verified to be >90% by flow cytometry following staining for CD4. Isolated CD4+ T cells were cultured in complete Roswell Park Memorial Institute (RPMI) medium consisting of RPMI-1640 (Fisher Scientific, cat. no. 21870092) supplemented with 10% fetal calf serum (FCS), 10 mM HEPES (Sigma-Aldrich, cat. no. H0887-100ML), 2 mM glutamine (Fisher Scientific, cat. no. 25030081), 1 mM sodium pyruvate (Fisher Scientific, cat. no. 11360070), 100 U/ml penicillin/streptomycin (PenStrep; Fisher Scientific, cat. no. 15140122), 20 IU/ml recombinant human IL-2 (R&D Systems, cat. no. BT-002-GMP-01M), and 5 ng/ml recombinant human IL-7 (Fisher Scientific, cat. No. 207-IL-050). Complete RPMI containing IL-2 and IL-7 is referred to as cRPMI++. Primary CD4+ T cells were activated using 6.25ul/mL ImmunoCult Human CD3/CD28/CD2 T cell activator (STEMCELL Technologies, cat. no. 10990) at a cell density of 10^6 cells/ml.

### HIV-1 virion preparation

HIV stocks for a replication-competent GFP-expressing HIV molecular clone, NLENG1I, derived from the CXCR4-tropic NL4-3 strain and referred to here as HIV-GFP, were prepared as previously described (PMID: 42013838). Briefly, HEK293T cells were seeded at 10^7 cells per T175 and T300 flasks in 25 mL of complete DMEM medium. The following morning, when cells reached approximately 70–80% confluency, 10 μg of viral plasmid DNA, quantified by Qubit, was transfected using PolyJet In Vitro DNA Transfection Reagent (Fisher Scientific, cat. no. SL100688) according to the manufacturer’s instructions in a BSL-3 facility. Viral supernatants were collected at 48 and 72 h, pooled, and filtered through a 0.45-μm PVDF filter (Millipore Sigma, cat. no. SCHVU05RE). Virus was then precipitated overnight at 4 °C in 8.5% polyethylene glycol (PEG6000; Fisher Scientific, cat. no. 5288771KG) and 0.3 M sodium chloride. The viral supernatant was centrifuged at 3,500 rpm for 20 min, and the resulting virus preparation was concentrated 100-fold by resuspension in 0.5 mL PBS. Aliquots were flash-frozen on dry ice and stored at −80 °C.

### CD4+ T cell infection with HIV

HIV infections were performed by spinoculation as previously described (PMID: 42013838). Briefly, cells were mixed, counted, and normalized to 5e6/ml in pre-existing culture medium before aliquoting 5 × 10^5 cells/well into 96-well V-bottom plates. Concentrated HIV was added to each well, gently mixed, and allowed to equilibrate at 37°C for 20 minutes. Subsequently, cells were centrifuged at 1200 × g for 2 hours at 22°C. Following spinoculation, cells were collected and cultured in 200 μl cRPMI++ at 2.5×105 cells/well in 96-well U-bottom plates. All HIV infections and subsequent culture of HIV-infected cells were performed in a BSL-3 facility. Mock-infected samples were subjected to the same spinoculation and culture conditions, but PBS was added to the wells instead of HIV. Mock- and HIV infected samples were cultured in separate 96-well U-bottom plates, but incubated together in the BSL-3 facility.

### Measuring HIV infection by Flow Cytometry

From HIV and Mock plates, 100μl of cell suspension was removed from randomly sampled wells and replated into clean 96-well V-bottom plates. The randomized test samples were mixed with 100ul of 2% PFA in PBS (final concentration 1% PFA). Cells were incubated at RT for 30 min to inactivate the virus for flow cytometry analysis of cell viability and percent GFP positivity (measure of HIV infection). Flow cytometric analysis was performed using an Attune NxT flow cytometer (Thermo Fisher Scientific).

### Preparation of Metabolomics Samples

After verifying viability and HIV infection, individual wells from Mock and HIV infected plates were pooled by donor and mixed gently prior to cells being counted (total culture volume for each condition and donor was around 20ml). Cells were aliquot into technical replicates at 3.4-5.0×10^6 cells per tube replicates. Due to lower yield in the HIV infected samples, fewer aliquots and technical replicates were generated for the HIV infected samples compared to mock-infected; however, each donor and each condition had a minimum of two technical replicates. Cell pellets were washed with chilled PBS 3 times. After the final wash, all PBS was removed and cells were resuspended in 1mL of methanol extraction buffer (80% MeOH, 20% water). Samples were placed on dry ice for 15 minutes. Samples were then centrifuged at 14000 RPM at 4C for 10 min and the supernatants transferred to fresh clean tubes. Samples were centrifuged again at 14000 RPM at 4C for 10 min, and samples were transferred to MC centrifugal filters (0.22um pore size, hydrophobic PVDF 0.5mL), with samples being loaded and spun at 1200 RPM for 1 min (samples loaded twice 2×500uL such that the full sample is loaded onto a single filter). The supernatants were dried using a speed vacuum, and resuspended in 80% LC-MS grade acetonitrile and 20% LC-MS grade water. The metabolite solution was transferred to HPLC vials and transported to the UT Southwestern Medical Center Metabolomics Core Facility. Samples were stored at −80 °C until processed on a mass spectrometer. The core facility provided the metabolic profiling of the samples using targeted metabolomics.

### LC-MS/MS Instrumentation System

LC-MS/MS mass spectrometric analyses were performed on a Sciex QTRAP 6500+ mass spectrometer equipped with an electrospray ion (ESI) source. The ESI source was used in both positive and negative ion modes, configured as follows: Ion Source Gas 1 (Gas 1), 40psi; Ion Source Gas 2 (Gas 2), 35 psi; curtain gas (CUR), 50 psi in the negative polarity mode and 45 psi in the positive polarity mode; source temperature, 550 °C; and ion spray voltage (IS), +4800 V(+) and −4500 V (−). The mass spectrometer was coupled to a Shimadzu HPLC (Nexera X2 LC-30AD). The system is controlled by Analyst 1.7.3 software.

### Chromatography conditions

Hydrophilic interaction chromatography was performed using a SeQuant® ZIC®-pHILIC 5 μm polymeric 150 × 2.1 mm PEEK coated HPLC column (Millipore Sigma, USA). The column temperature, sample injection volume, and flow rate were 45 °C, 5 μL, and 0.15 mL/min respectively. HPLC conditions were as follows: Solvent A: 20 mM ammonium carbonate including 0.1% Ammonium hydroxide and 5uM Medronic acid. Solvent B: Acetonitrile. Gradient pattern was 0 min: 80% B, 20 min: 20% B, 20.5 min 80% B, 34 min: 80% B.

### Targeted LC-MS/MS Metabolite Identification and Quantification

A targeted liquid chromatography–tandem mass spectrometry (LC–MS/MS) method was employed to monitor more than 200 metabolites using multiple reaction monitoring (MRM) in both positive and negative ionization modes. Data processing was performed using MultiQuant software (SCIEX). Relative metabolite abundance was assessed by comparing chromatographic peak areas of each detected metabolite between the two experimental groups. The list of metabolites used for targeted metabolite identification can be found in **Supplemental Data S1**.

### Data Integration and Batch Effect Modeling

5 mock and 2 HIV samples from each of the 2 donors of experiment 1 as well as 3 mock and 3 HIV samples from each of the 2 donors of experiment 2 were analyzed together. Technical replicates were averaged to make one biological replicate per condition per donor within each experiment. 13C metabolites were excluded from statistical analysis due to being used as internal standards. Metabolites’ raw abundance values were normalized using the Relative Log Expression (RLE) method, and data were log2-transformed before statistic tests were performed using Generalized Linear Mixed-Effects Models (GLMER) followed by Wald tests for differences between the mock and HIV conditions. Batch and donor effects were modeled using GLMER to account for differences caused by those factors. Benjamini-Hochberg’s False Discovery Rate (FDR) method was used to adjust p-values of multiple comparisons. **Significantly altered metabolites were reported at fold change > 1.5 or < 0.67, and FDR < 0.05.** The analysis was performed using the Morisson Laboratory’s Omics Data Analyzer (ODA) 2.2.9 tool with R 4.5.0.

To cite ODA, please refer to http://www.ncbi.nlm.nih.gov/pmc/articles/pmc

### Metabolomics and HIV-related Protein Analysis

Metabolites were first mapped from common names to KEGG compound IDs using the ID conversion web tool on the MetaboAnalyst 6.0 website. Then, using the KEGG API (v119.0), compound IDs were related to KEGG reactions, reactions to KEGG orthologs, and orthologs to proteins; this approach limits metabolite-to-protein relationships to those where the metabolite is directly produced, consumed, or used as a cofactor by that protein. Proteins that directly produce, consume or use as a cofactor any significantly regulated metabolites were then extracted. This protein list was filtered to highlight proteins involved in HIV using two previously reported publications: 1) HIV-human protein interactions were extracted from an affinity purification mass spectrometry (AP-MS)-derived network^27^; and 2) HIV anti-viral and pro-viral factors were extracted from a recent report using genome-wide CRISPR-activation and CRISPR-knockdown screens from HIV infected CD4+ T cells^17^. Extracted HIV-host and functionally relevant proteins were mapped to regulated metabolites and visualized as a network using the Cytoscape (v3.10.3) visualization application^52^.

## Acknowledgments

We would like to thank the Nevan Krogan lab and Alexander Marson at San Francisco J. David Gladstone Institutes for providing the human samples, proteomic datasets, and guidance during this project. We would also like to thank Dr. Zhiyu Zhao at University of Texas Southwestern for her insight and assistance with our dataset integration and batch effect modeling.

