## Supplementary Figure 1 for "Metabolic analysis of HIV-1 infection in primary human CD4+ T cells"

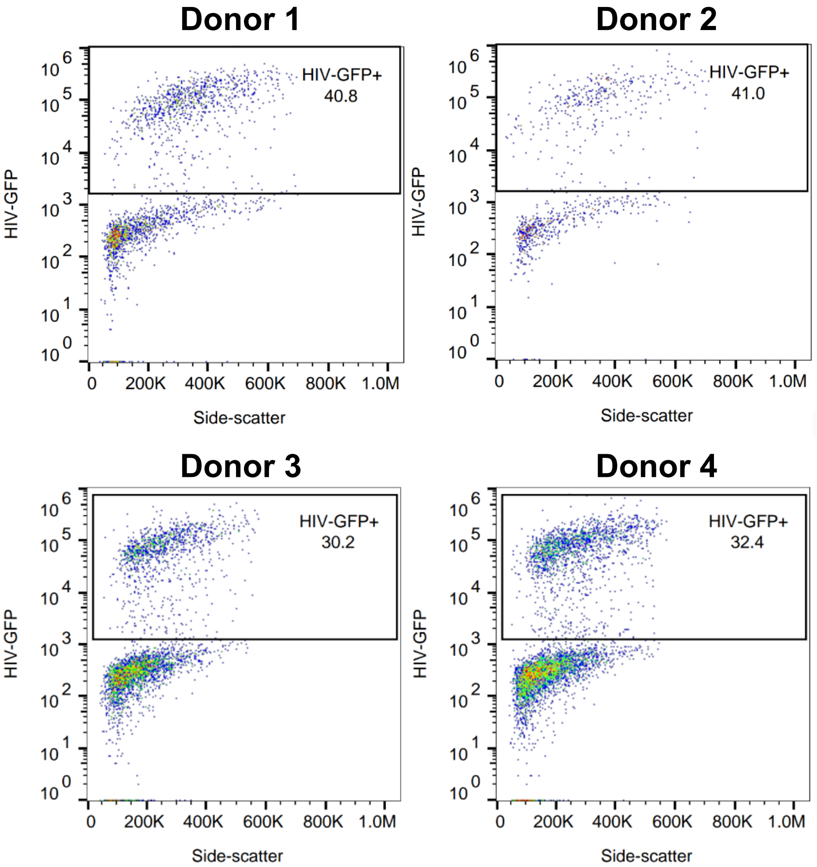


**Supplemental Figure 1.** Flow Cytometry data of the HIV-GFP of the HIV+ primary CD4+ T lymphocytes of Donor 1-4.
