## Supplementary Figure 2 for "Metabolic analysis of HIV-1 infection in primary human CD4+ T cells"

**Supplementary Figure 2a. Universal**

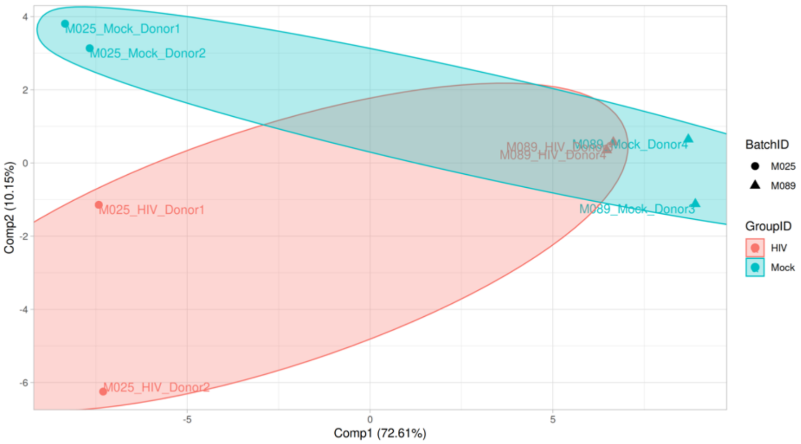


**Supplementary Figure 2b. All-inclusive**

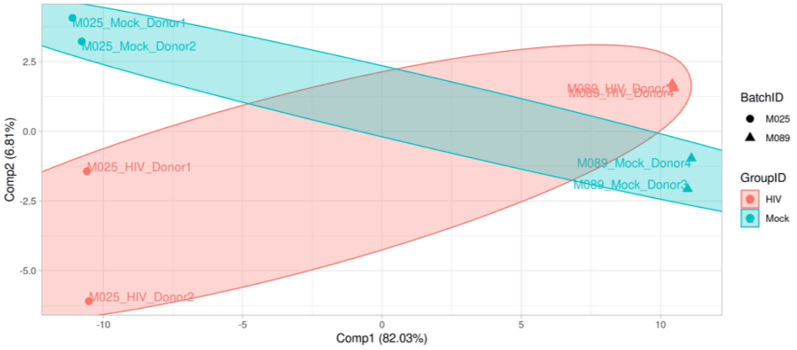


**Supplemental Figure 2.** Principal component analysis plots of the Universal and All-Inclusive donors 1-4. HIV+ donor samples are in red shaded ovals, with the Mock samples in blue shaded ovals. Samples from the donors in the first batch of samples (M025) are notated by circle symbols, with the batch two donor samples (M089) notated by triangle symbols.
