## Supplementary Figure 3 for "Metabolic analysis of HIV-1 infection in primary human CD4+ T cells"

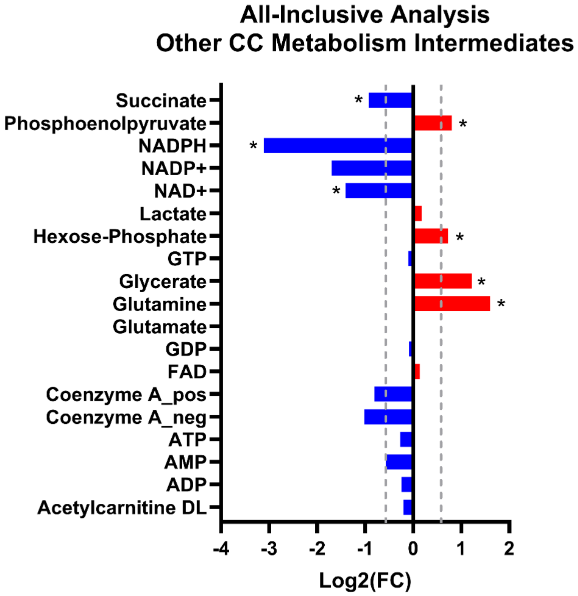


**Supplemental Figure 3.** Other all-inclusive central carbon metabolism intermediates. Elevated metabolites are in red, and lowered metabolites are in blue. *Significance = FC <0.67 or >1.5 and FDR <0.05.
