## Supplementary Figure 4 for "Metabolic analysis of HIV-1 infection in primary human CD4+ T cells"

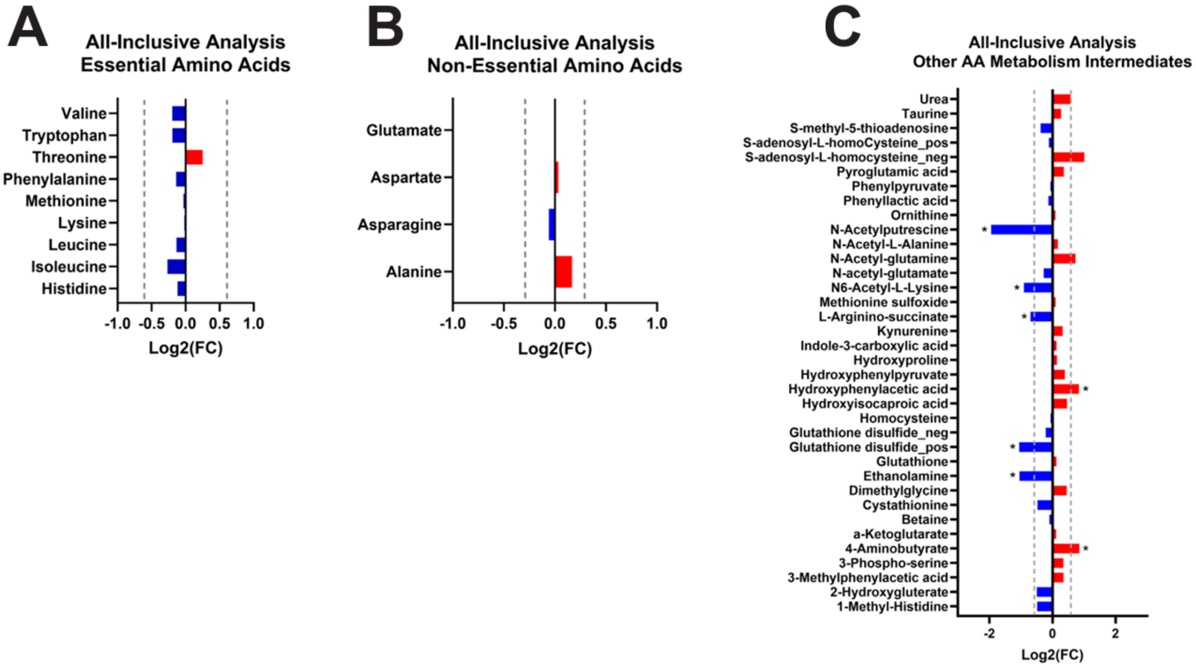



**Supplemental Figure 4.** All-Inclusive essential, non-essential, and other amino acid metabolism intermediates. *Significance = FC <0.67 or >1.5 and FDR <0.05.
